# Structure-guided discovery of zinc enzymes and prediction of acetophenone reduction activity

**DOI:** 10.64898/2026.11.25.769289

**Authors:** Qingchuan Xu, Yinhuan Zhou, Yilei Han, Zheng Liu, Diannan Lu

**Author notes:** Corresponding author: Diannan Lu.

## Abstract

Advances in artificial metalloenzyme design have expanded the range of reactions accessible to enzymes, yet the diversity of available scaffolds remains limited. Experimental activity data for individual non-native reactions are scarce, making it difficult to establish how the environment around a metal center shapes catalysis across scaffolds. Using phenylsilane-driven asymmetric reduction of acetophenone as a model reaction, we developed a workflow that combines structure-guided mining, experimental activity assays, and small-sample machine learning. We used the Zn–His₃ coordination motif to mine experimental Protein Data Bank structures and AlphaFold predictions and grouped 2,660 candidate sequences into 200 structural clusters. Of 25 samples assayed, eight met the 10% apparent-yield threshold, including the positive enzymatic control. To evaluate small-sample learning, we assembled literature-derived training sets that differed in scaffold diversity. Training on the larger, more diverse dataset substantially improved recall on the experimental test set. Feature ablation identified contributions from pocket and tunnel geometry, hydrophobicity and solvent exposure, and local packing and metal coordination. These results provide a basis for discovering natural enzyme scaffolds with non-native activities from structural data.

## 1 Introduction

Enzymes are widely used in pharmaceutical manufacturing, fine chemical synthesis, food processing, agriculture, and other industrial biotransformations. Enzyme engineering can expand the range of accessible products while improving manufacturing efficiency and sustainability [1–3].

Artificial metalloenzyme engineering has advanced rapidly, with many approaches redesigning existing scaffolds around predefined catalytic motifs, known coordination geometries, or physicochemical constraints [4–8]. De novo design can also generate new scaffolds [5, 9–12]. These scaffolds can require optimization for folding and expression, making naturally occurring proteins an alternative starting point for engineering enzymes for non-native reactions [13, 14]. The potential of natural protein structure space as a source of scaffolds for catalytic sites remains underexplored.

Many approaches to enzyme discovery and functional annotation rely on sequence similarity, conserved motifs, or structural similarity [15–17]. Quantitative relationships between catalytic activity and local three-dimensional structure, particularly the active-site microenvironment, remain poorly resolved. Establishing these relationships could aid enzyme engineering and provide experimentally grounded constraints for *de novo* metalloenzyme design [7, 18]. Machine-learning approaches have been developed to distinguish catalytic metal sites and to predict enzyme–substrate relationships [19–24]. These models are generally trained across diverse activities. Resolving the structural determinants of a single reaction calls for reaction-specific data, particularly when the goal is to recover active candidates on previously unseen scaffolds.

Many natural proteins still lack detailed experimental characterization, and activity measurements for individual non-native reactions are particularly sparse. These gaps limit the data available for training and evaluating predictive models [25–27]. The Protein Data Bank (PDB) and AlphaFold Protein Structure Database (AlphaFold DB) have expanded the protein structure space available for analysis [25, 26, 28], enabling structure-guided activity prediction, protein design, and searches for new catalytic scaffolds [9–11, 13, 16, 17]. Protein structures reveal the spatial arrangement of catalytic residues and the physicochemical environment around an active site, providing a basis for screening proteins for a target reaction [6, 7, 18]. Combining structure-based screening, experimental assays, and model training can identify candidate enzymes while generating reaction-specific activity data for subsequent predictions [21, 25–27].

We used the asymmetric reduction of acetophenone by zinc metalloenzymes as a model reaction (Fig. 1A). The reaction produces a chiral alcohol under mild conditions. The small ketone substrate and relatively simple reaction mechanism make it possible to examine access to the zinc site and to quantify yield and enantioselectivity. Ji et al. characterized the zinc active site of carbonic anhydrase and proposed that phenylsilane-mediated ketone reduction proceeds through a mononuclear zinc hydride intermediate [14]. Engineering studies on carbonic anhydrase, CpCR, and TbSADH, together with *de novo* design studies on metallo-ketoreductases, provide experimental activity data [12, 14, 29, 30]. These data allow us to ask whether zinc-site accessibility, pocket geometry, and the local microenvironment help identify active candidates from small training sets. Hoffnagle and Tezcan constructed metalloproteins with related Zn–His₃ motifs and observed different activities for ketone reduction in constructs with different zinc-site accessibility [7]. Xu et al. used a predefined three-dimensional catalytic motif to design protein scaffolds *de novo* and demonstrated that the site could support ketone reduction [12]. The limited scaffold diversity in these studies motivated us to screen and assay a structurally diverse set of natural proteins and to examine whether the structure–activity relationships learned from small datasets could transfer to unseen scaffolds.

**Figure 1.**
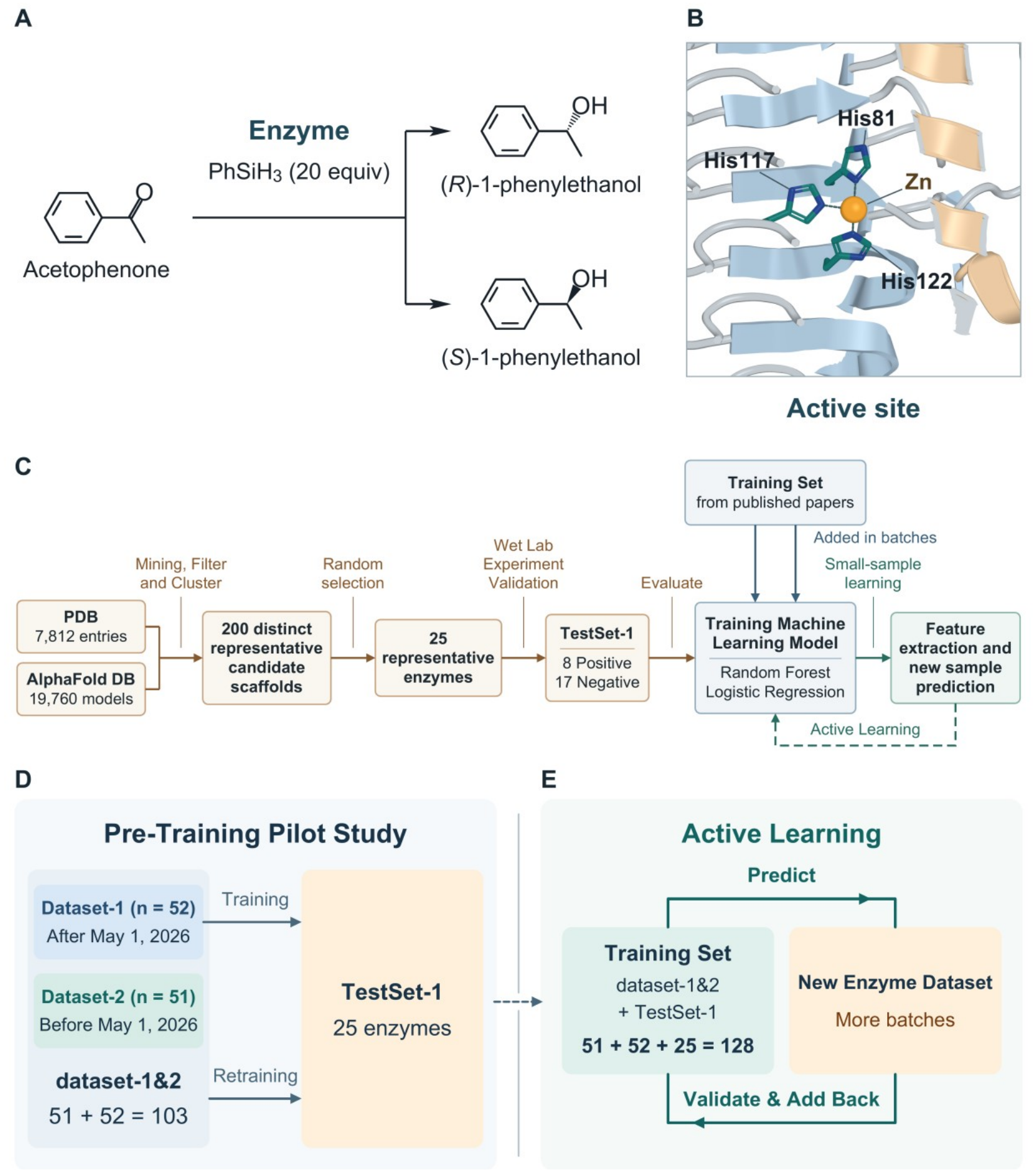
Candidate enzyme screening and the proposed active learning workflow for acetophenone reduction. (A) Enzyme-catalyzed reduction of acetophenone to *(R)*- or *(S)*-1-phenylethanol using phenylsilane (PhSiH₃, 20 equiv) as the reductant. (B) Zn–His₃ active site. The orange sphere denotes the zinc ion. Dashed lines indicate coordination by His81, His117, and His122. (C) Candidate mining, experimental validation, and model development. Candidates were screened and clustered using structures from the Protein Data Bank (PDB) and AlphaFold Protein Structure Database (AlphaFold DB), then tested experimentally. Random forest and logistic regression models were trained on data from the literature and evaluated on TestSet-1. (D) Initial modeling experiments. Models were first trained on Dataset-1 (52 samples) and then retrained on the combined Dataset-1&2 (103 samples). Both models were evaluated on TestSet-1. (E) Proposed active learning loop. Dataset-1&2 and TestSet-1 would be combined into an initial training set of 128 samples. New candidates would be prioritized and tested in batches, and the resulting activity measurements would be incorporated to update the model.

We developed an active-site-centered workflow that links structure-guided mining, experimental validation, and learning from local structural descriptors. We first assembled training data from published activity measurements for zinc enzymes. We mined the PDB and AlphaFold DB [26, 28], screened structures for the zinc coordination motif [18], and clustered candidates to obtain representative scaffolds [16, 31]. We used activity and selectivity measurements from 24 library candidates and one positive enzymatic control to construct TestSet-1 (Fig. 1C). We then trained random forest and logistic regression models using physically interpretable descriptors of the local active-site structure [19, 20]. The same test set was used to compare predictive performance before and after expanding the literature-derived training set from 52 to 103 samples (Fig. 1D). In a planned active-learning extension [32, 33], TestSet-1 will be combined with the literature-derived training set to yield 128 labeled samples. Predictions and experimental assays will be performed in batches, and the new measurements will be used to update the model and refine subsequent searches for natural zinc-enzyme scaffolds with previously unreported ketone reduction activity (Fig. 1E).

## 2 Results

### 2.1 Mining Candidate Ketoreductases Using the Zn–His₃ Motif

We used previously characterized ketone reductions as a starting point and examined the catalytic environments and active sites of zinc-containing carbonic anhydrases and their engineered variants known to catalyze asymmetric ketone reduction [14]. The *de novo* design of zinc-dependent ketoreductases based on the active site of carbonic anhydrase II provided a further precedent [12]. Using the local environment within 5 Å of the carbonic anhydrase active site as a structural reference, we searched for the coordination of a single Zn ion by three histidines (His). We mined two complementary sources for candidates: experimentally determined structures in the PDB and the more diverse set of proteins represented in UniProtKB [28, 34]. Both screens were restricted to bacterial proteins to improve compatibility with subsequent heterologous expression in *Escherichia coli*. Of the more than 250,000 structures in the PDB, 7,812 contained a deposited Zn ion and a bacterial protein entity, and 1,263 of these contained imidazole nitrogens from at least three different histidines within 3.2 Å of the same Zn ion. Among 574,627 manually reviewed Swiss-Prot entries, 19,801 bacterial protein sequences carried the Zinc (KW-0862) keyword. Matching UniProt accessions yielded 19,760 archived AlphaFold models [26]. To accommodate differences in histidine arrangement across scaffolds, we retained models in which all pairwise distances among the imidazole-ring centroids of three distinct histidines in the same chain were ≤8.0 Å. This initial filter yielded 6,365 models. In the second screening stage, we limited chain length to 550 amino acids to reduce the risk and cost of unsuccessful expression. We also required predicted local distance difference test (pLDDT) scores of ≥90 for all three histidines in each AlphaFold candidate site to limit the influence of low-confidence conformations on distance estimates. This stage retained 1,125 PDB structures and 2,635 AlphaFold models. Merging both sets and removing exact amino acid sequence duplicates yielded 2,660 unique sequences (Fig. 2A). To reduce redundant testing and cover a broader range of scaffolds, we clustered the structures with Foldseek [16] using a TM-score threshold of ≥0.70 and alignment coverage of ≥70% for both structures. This yielded 200 structural clusters (Fig. 2B). Representatives of 118 clusters (59%) had complete or partial Enzyme Commission (EC) annotations spanning the seven major classes (EC 1–7, Fig. 2D). Representatives of the remaining 82 clusters (41%) lacked EC annotations.

**Figure 2.**
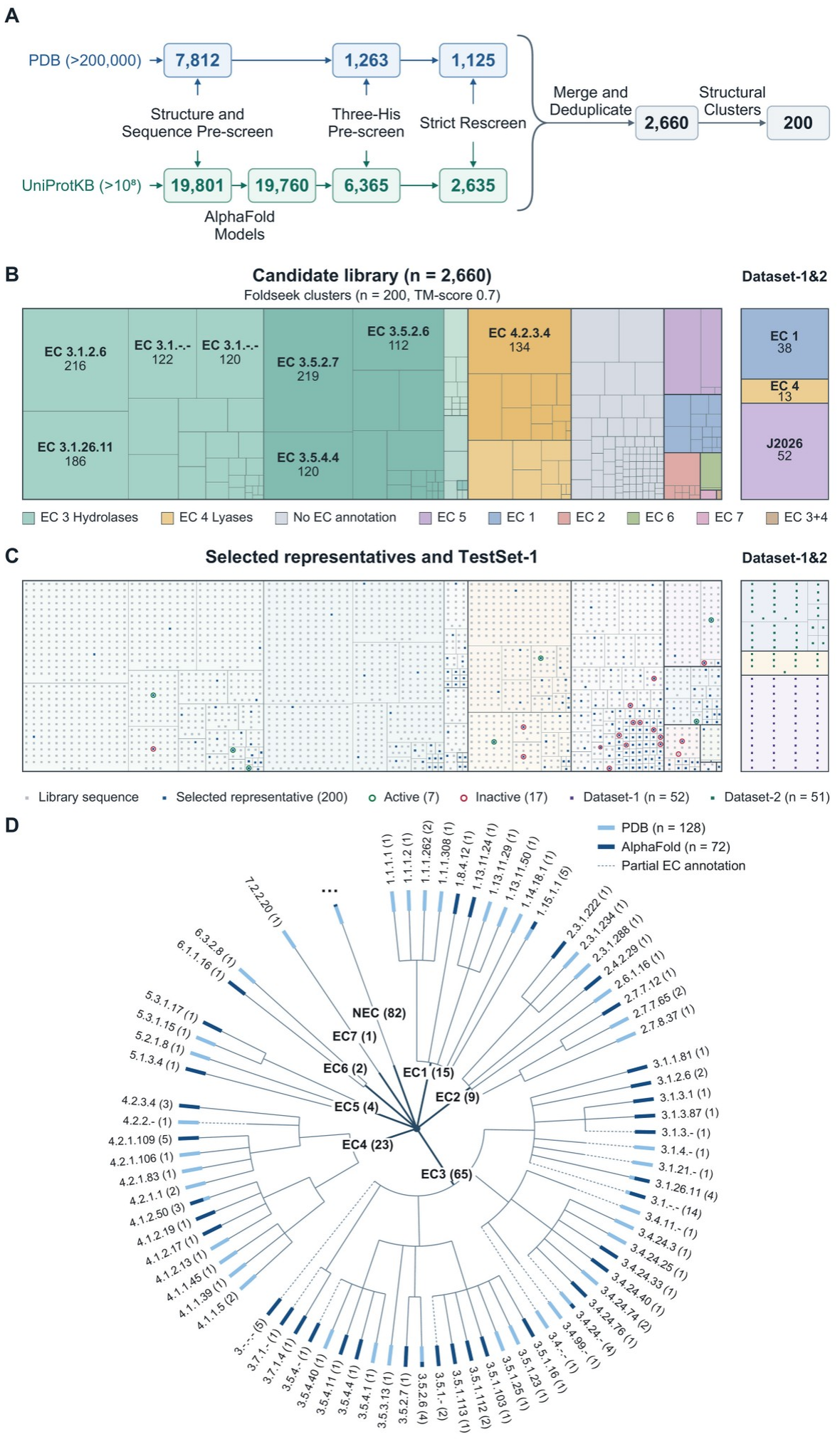
Construction and analysis of the candidate protein library for ketone reduction. (A) Library construction. Screening experimentally determined PDB structures and AlphaFold models corresponding to UniProtKB sequences yielded 2,660 candidate sequences after the sets were merged and deduplicated. (B) Structural clustering. The candidate sequences were divided into 200 structural clusters. Rectangle area indicates the number of sequences in a cluster, and color indicates the EC class of its representative. (C) Representative selection and activity labeling. Gray squares indicate candidate sequences, and blue squares indicate one representative per cluster. Green and red circles mark active and inactive samples, respectively, among the 24 candidates in TestSet-1 drawn from the library. (D) Classification of representative proteins. A radial dendrogram shows the EC classifications of the original cluster representatives. Light-blue and dark-blue terminal bars indicate experimentally determined PDB structures and predicted AlphaFold structures, respectively.

To identify unconventional protein scaffolds that could catalyze acetophenone reduction, we screened candidates across several functional categories, including proteins without EC annotations. The candidate set included hydrolases (EC 3), lyases (EC 4), and enzymes from other classes. Some EC 4 candidates had conformations similar to those of the reference enzymes. We applied the same computational criteria to structurally similar proteins lacking EC annotations. We chose one or two representatives from each of the 200 structural clusters and randomly selected 24 candidates from among these representatives, aiming to cover as many of these categories as possible (Fig. 2C). The 24 candidates were assayed for acetophenone reduction alongside one positive control and one empty-vector control.

### 2.2 Experimental Characterization of Acetophenone Reduction Activity and Enantioselectivity

Candidate enzymes were expressed by IPTG induction following transformation of *E. coli*. We assayed each enzyme in four preparations: crude enzyme extract, purified enzyme without added zinc, purified enzyme supplemented directly with 1.5 equiv of zinc, and purified enzyme supplemented with 10 equiv of zinc and subsequently dialyzed for 12 h (Fig. 3A).

**Figure 3.**
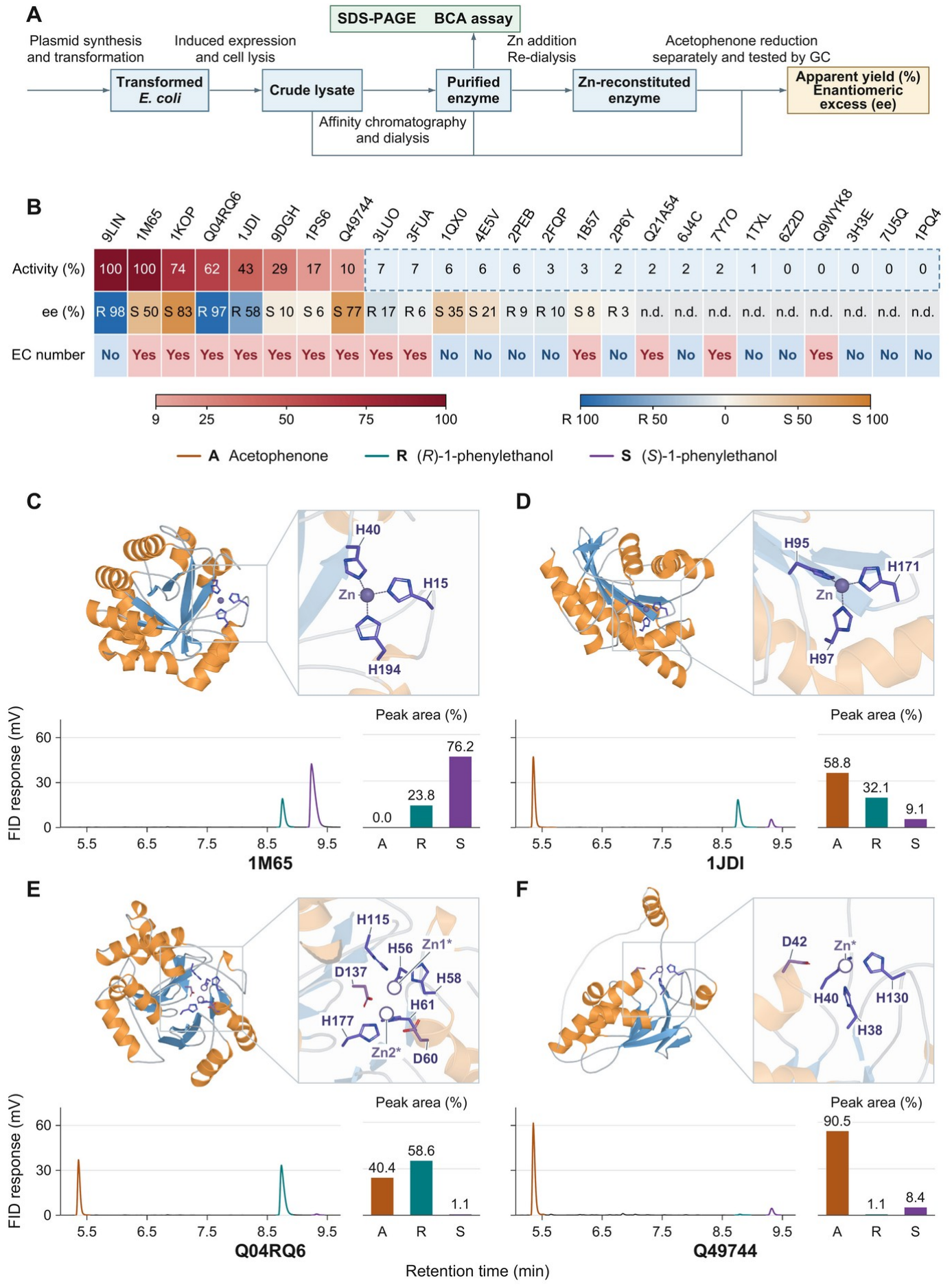
Screening for acetophenone reduction activity and zinc sites in representative enzymes. (A) Candidate expression, purification, zinc reconstitution, and activity assays, including determination of apparent yield and enantiomeric excess (ee) by gas chromatography. (B) Acetophenone reduction activity, product ee, and Enzyme Commission (EC) annotations of candidate enzymes. Darker red indicates higher apparent yield, and dashed boxes mark samples with low activity. Blue and orange in the ee row indicate a predominance of the *(R)*- and *(S)*-product, respectively, and color intensity indicates the magnitude of ee. n.d., not determined. (C–F) Overall enzyme structures, close-up views of their zinc sites, and chiral gas chromatograms of the reaction mixtures. Orange, blue, and gray denote α-helices, β-sheets, and loops, respectively. Solid spheres represent zinc ions resolved in experimental structures, and dashed lines show coordination by neighboring residues (C, D). Open circles with asterisks indicate inferred zinc sites in predicted structures (E, F). Chromatograms show the flame ionization detector (FID) response as a function of retention time. Bars show the percentage of the combined area contributed by each of the three peaks. A, R, and S denote residual acetophenone, *(R)*-1-phenylethanol, and *(S)*-1-phenylethanol, respectively.

After the reaction, the upper organic phase was collected and analyzed by chiral gas chromatography (GC). Under the conditions used, the substrate eluted at approximately 5.5 min and the two product peaks at approximately 8.7 and 9.2 min. The product peaks were provisionally assigned to the *(R)*- and *(S)*-enantiomers, respectively. Representative chromatograms are shown in Fig. 3C–F. We used the highest apparent yield measured across the four conditions as each sample’s activity measure and reported the corresponding enantiomeric excess (ee). A sample was classified as active if its highest apparent yield was at least 10%.

Of the 25 enzyme samples included in the analysis, eight were active and 17 fell below the activity threshold (Fig. 3B). The preparation supplemented with zinc and then dialyzed had the highest mean apparent yield, and the crude extract had the lowest. Given the known zinc dependence of the target enzymes, supplementation may replace zinc lost during imidazole elution and promote occupancy of the catalytic sites. More tightly bound zinc may then remain associated with the protein during dialysis. Of the eight active samples, 9LIN was the known positive control. Another, 1KOP, is an α-carbonic anhydrase (EC 4.2.1.1), and the related human α-carbonic anhydrase II has been experimentally shown to catalyze asymmetric ketone reduction [14]. Ketone reduction product signals were detected for six other candidate enzymes (Table 1), with 1M65 reaching the highest apparent yield of 100% (Fig. 3C). These active proteins had complete or partial EC annotations, and no activity was detected among the proteins without EC annotations in this screen (Fig. 3B). These results suggest that the local chemical environments of enzyme scaffolds may favor conversion of non-native substrates and support the search for new catalytic activities among enzymes with different native functions.

**Table 1.** Native functions and apparent acetophenone reduction yields of six candidates.

| **Sample** | **Protein** | **EC number** | **Basis of EC assignment** | **Native function or annotation** | **Maximum apparent yield** |
|---|---|---|---|---|---|
| 1M65 | Putative phosphatase YcdX | 3.1.3.– | Partial EC assignment | Hydrolyzes p-nitrophenyl phosphate *in vitro* [35]. The physiological substrate is unknown. | 100.00% |
| Q04RQ6 | Glyoxalase II (GloB) | 3.1.2.6 | Annotated | Predicted to hydrolyze lactoylglutathione to D-lactate and glutathione. | 62.00% |
| 1JDI | L-Ribulose-5-phosphate 4-epimerase (AraD) | 5.1.3.4 | Reported for this enzyme | Converts L-ribulose 5-phosphate to D-xylulose 5-phosphate. | 43% |
| 9DGH | Engineered construct of L-rhamnulose-1-phosphate aldolase (RhuA) | 4.1.2.19 | Reported for parent enzyme | The parent enzyme catalyzes the reversible cleavage of L-rhamnulose 1-phosphate to dihydroxyacetone phosphate and L-lactaldehyde. | 29% |
| 1PS6 | 4-Hydroxythreonine-4-phosphate dehydrogenase (PdxA) | 1.1.1.262 | Reported for this enzyme | Produces aminoacetone phosphate during vitamin B6 biosynthesis. | 17% |
| Q49744 | Putative ribonuclease Z (RNase Z) | 3.1.26.11 | Annotated | Predicted to remove the 3′ trailer from precursor tRNA. | 10% |

Structure-guided mining allowed us to experimentally verify promiscuous asymmetric ketone reduction by two zinc enzymes, glyoxalase II (GloB, EC 3.1.2.6) [36] and L-ribulose-5-phosphate 4-epimerase (AraD, EC 5.1.3.4) [37]. To our knowledge, this is the first verification of this activity for these enzymes. Q04RQ6 showed the highest enantioselectivity, with an apparent yield of approximately 62% and an enantiomeric excess (ee) of approximately 97% (Fig. 3B, E). The major product was provisionally assigned the *(R)*-configuration. Q04RQ6 is annotated as glyoxalase II, a member of a hydrolase family that catalyzes the hydrolysis of S-D-lactoylglutathione. Hydroxide activated by the metal center attacks the substrate thioester carbonyl to form a tetrahedral intermediate. Cleavage of the C–S bond then releases D-lactate and glutathione [38, 39]. This addition is analogous to hydride (H⁻) transfer in ketone reduction in that nucleophilic attack converts a trigonal-planar carbonyl carbon into a tetrahedral center. 1JDI gave a maximum apparent yield of 43% and 58% ee in favor of the *(R)*-enantiomer (Fig. 3B). In the representative chromatogram, the *(R)*- and *(S)*-1-phenylethanol peaks accounted for 32.1% and 9.1% of the combined peak area for acetophenone and both enantiomers, respectively (Fig. 3D). In the native zinc-dependent reaction catalyzed by this epimerase, the C3–C4 bond of L-ribulose 5-phosphate is cleaved, and zinc stabilizes the resulting enolate. The other fragment reorients within the active site and recombines with the enolate, inverting the configuration at C4 to yield D-xylulose 5-phosphate [40]. This aldol addition is analogous to hydride transfer in asymmetric ketone reduction in that facially selective nucleophilic addition to a planar carbonyl determines the configuration at the hydroxyl-bearing carbon.

### 2.3 Development and Evaluation of Models for Predicting Acetophenone Reduction Activity

After obtaining the experimental activity measurements, we asked whether machine learning could retrospectively predict these outcomes. We compiled ketone reduction assay results for 103 proteins or protein variants from published studies. Of these, 52 came from the *de novo* design study by Xu et al. (2026) [12] and represented seven designed scaffold families. The remaining samples were drawn primarily from studies of CpCR by Gu et al. (2024) (17 samples) [29], carbonic anhydrase by Ji et al. (2021) (13 samples) [14], and TbSADH by Qu et al. (2019) [30]. We split the data using 1 May 2026, as the cutoff. Records after the cutoff were assigned to Dataset-1, and records before it were assigned to Dataset-2. Only Dataset-1 was used for training in the first stage, whereas the combined data were used in the second stage (Fig. 4A). Samples were classified as positive if the ketone reduction yield or conversion was ≥10% under the conditions of the source study. Dataset-1 contained 14 positive (26.9%) and 38 negative samples, and Dataset-2 contained 37 positive (72.5%) and 14 negative samples.

**Figure 4.**
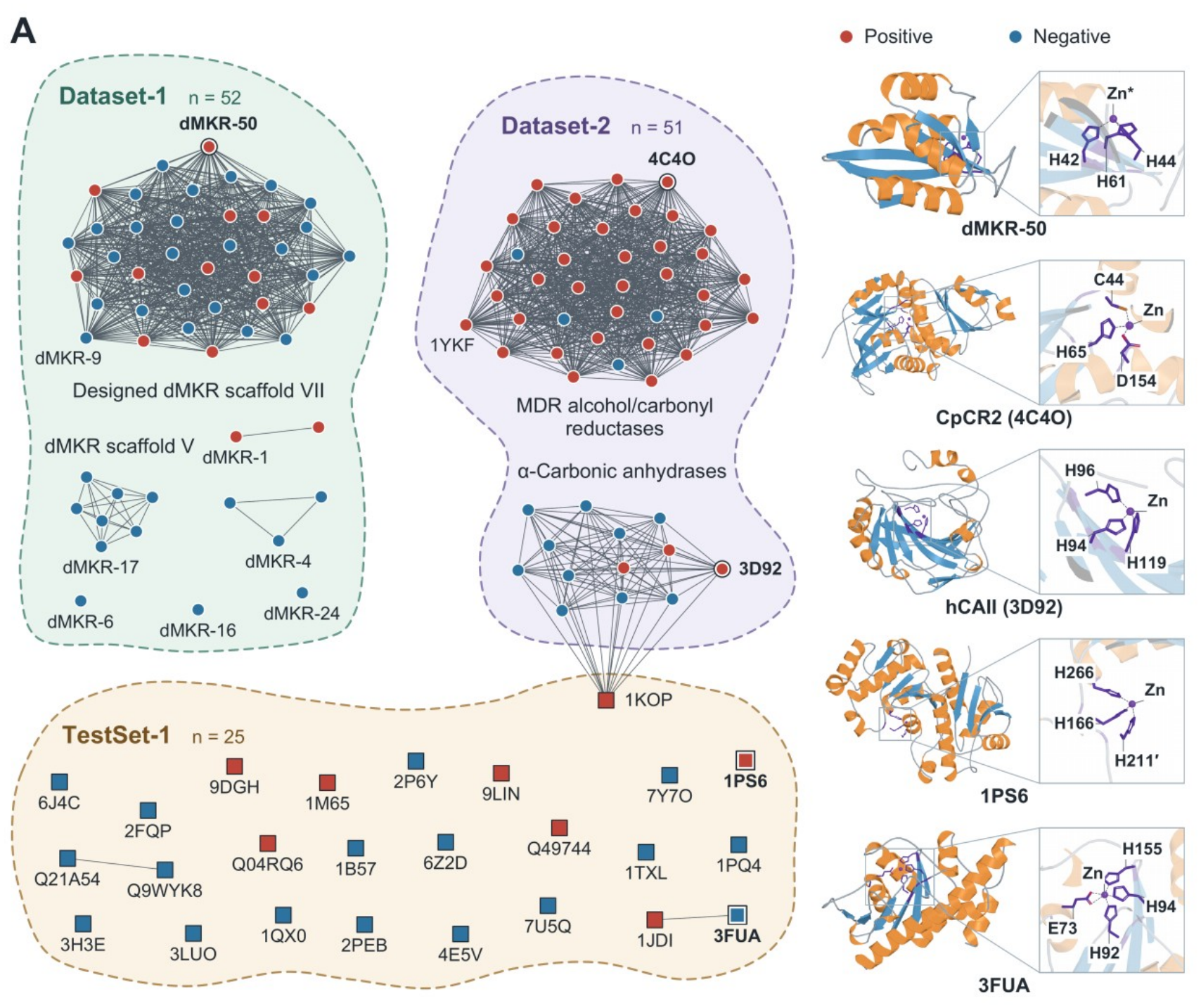
Structural similarity among proteins in the development and test sets. (A) Structural similarity network. Circles represent samples from Dataset-1 and Dataset-2, and squares represent samples from TestSet-1. Red and blue indicate active and inactive samples, respectively. An edge connects two proteins when the TM-scores normalized by each of the two chain lengths both exceed 0.70. The right-hand panels show the overall structures and zinc coordination sites of five representative proteins. Zn* denotes the position of zinc in the dMKR-50 model.

For Dataset-1, we evaluated 1,440 configurations based on 118 candidate structural features and selected an L2-regularized logistic regression model. The selected model used z-score standardization, an absolute Pearson correlation threshold of 0.80 for removing redundant features, and five input features. The regularization parameter was *C* = 0.05, and samples with predicted probabilities greater than 0.50 were classified as positive. The model ranked first in both development-set average precision (AP, 0.6802) and the model-selection score *J^∗^* (0.6793, Fig. 5A). The mean difference between training and validation AP was 0.0185, and the standard deviation across repeats was 0.0432. This configuration lay on the Pareto front when development AP, feature count, the training–validation AP gap, and variation across repeats were considered jointly.

**Figure 5.**
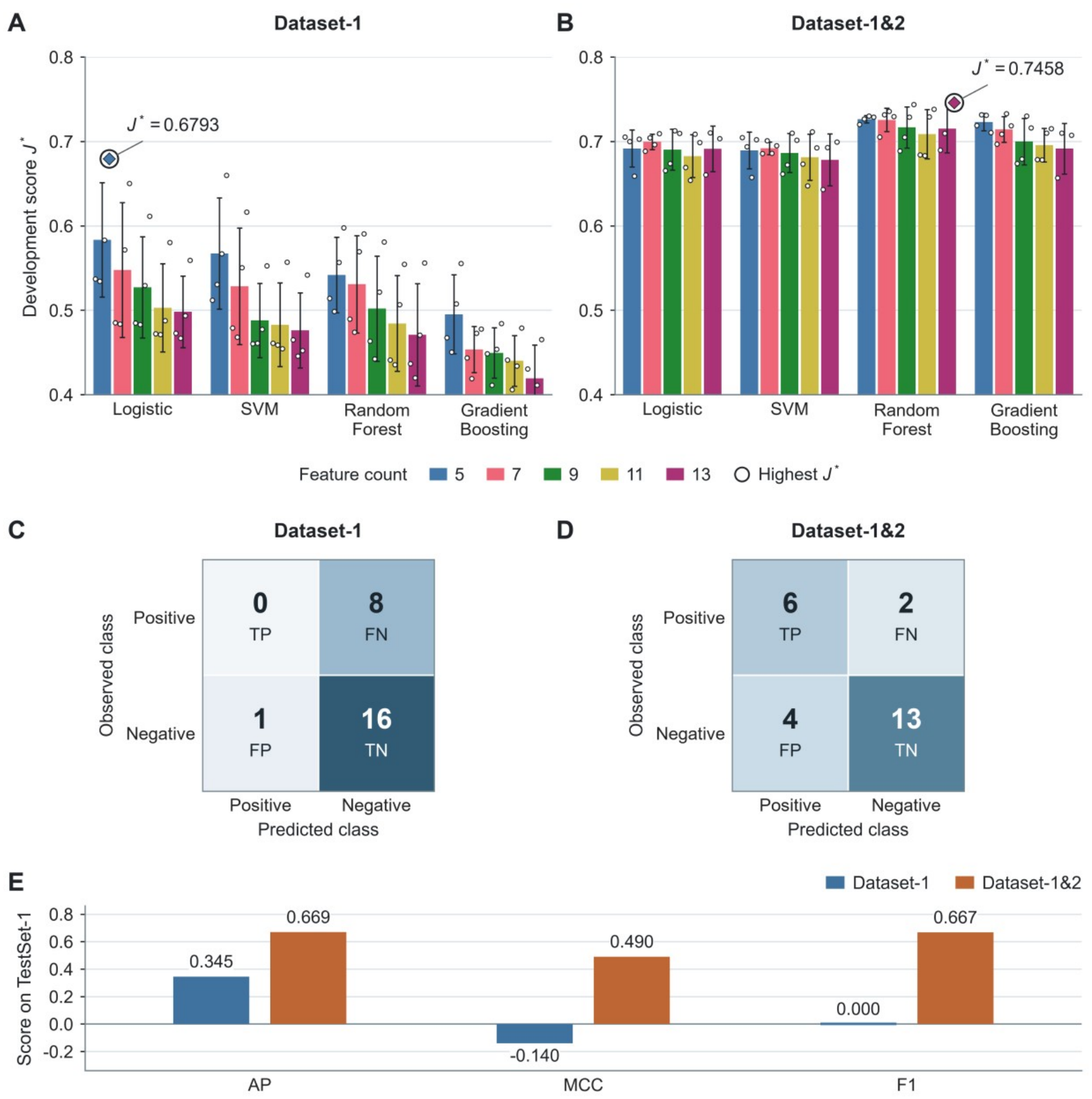
Model selection on the development sets and performance on the held-out test set. (A, B) Development scores *J^∗^* for logistic regression, support vector machines, random forests, and gradient boosting with 5, 7, 9, 11, or 13 features in Dataset-1 (52 samples) and Dataset-1&2 (103 samples), respectively. For each combination of algorithm, feature count, and absolute Pearson correlation threshold, each point shows the highest *J^∗^* among valid configurations. Bar heights show means across correlation thresholds, and error bars show ±1 sample standard deviation. In (B), the 13-feature group for each algorithm includes three thresholds. All other groups include four thresholds. Outlined diamonds indicate the best model for each development set. (C, D) Confusion matrices for the models selected in (A) and (B), respectively, evaluated on TestSet-1. The test set comprised 25 samples (eight positive and 17 negative). Rows show observed classes, and columns show predicted classes. Samples with a predicted probability greater than 0.50 were classified as positive. (E) Average precision (AP), Matthews correlation coefficient (MCC), and *F*_1_ score for each model on TestSet-1.

Across the four algorithm classes, L2-regularized logistic regression achieved the highest mean *J^∗^* (0.4810) and had the smallest mean training–validation AP gap and standard deviation across repeats. Its linear form and the L2 penalty on coefficient magnitudes may have reduced sensitivity to individual samples and chance correlations. Among models grouped by feature count, five-feature configurations had the highest mean *J^∗^* and mean development AP (0.5027 and 0.5691, respectively). Additional features require the estimation of more parameters in a linear model and may increase estimation variance, sensitivity to data splits, and the risk of overfitting.

We added Dataset-2, which comprised 51 proteins with activity measurements from the literature, to Dataset-1 and retrained the models on the resulting set of 103 proteins (Train103). We used the same 118 candidate structural descriptors, 1,440 candidate configurations, and training workflow. The penalty coefficients remained (0.03 , 0.30 , 0.30) for the model-selection score *J^∗^* . The selected random forest used 13 features, a quantile transformation to a normal distribution, and an absolute Pearson correlation threshold of 0.80 for removing redundant features. It comprised 200 trees, with at most five leaf nodes per tree and at least three training samples per leaf. Samples with predicted probabilities greater than 0.50 were classified as positive.

The 13-feature configuration ranked first in development AP and *J^∗^* , with scores of 0.8086 and 0.7458, respectively (Fig. 5B). The second-ranked nine-feature random forest scored 0.7900 and 0.7437, respectively. The two configurations had similar overall scores. The 13-feature model’s AP advantage of 0.0186 offset the larger penalties for feature count and the training–validation AP gap, giving it a *J^∗^* advantage of 0.0021. The larger model also captured a broader set of structural features, which may aid generalization and interpretation.

Among the four algorithms evaluated on Train103, random forests achieved the highest mean *J^∗^* (0.7042). Multiple split thresholds for a single feature allow a tree to capture nonmonotonic relationships, such as those in which intermediate values are most predictive. Successive splits also allow trees to capture interactions among features. A larger feature set provides more candidate splits for models trained on more data and also gives them more opportunities to fit spurious associations, leaving a risk of overfitting.

Expanding the training data from Dataset-1 to Dataset-1&2 increased the best development score *J^∗^* from 0.6793 to 0.7458, consistent with improved predictive performance and stability. After selecting and training the models, we assessed generalization on the same independent set of 25 experimentally tested proteins with distinct scaffold types. Training-set expansion increased the number of true positives from zero to six, with a precision of 0.60 (6/10) and recall of 0.75 (6/8) for the expanded-data model (Fig. 5C, D). Improvements on both the development and test sets (Fig. 5A,B, E) suggest that adding proteins with experimental activity measurements is a practical way to make use of a broader set of structural features and improve generalization in this workflow.

### 2.4 Feature Ablation and Structural Correlates of Reduction Activity

We performed feature ablation for the best model from each of the two development sets. The Dataset-1 logistic regression model retained five features (Fig. 6A), mainly describing pockets and channels, charge and electrostatics, and acidic and basic residues and the second coordination shell. After expansion to 103 proteins, the random forest retained 13 features (Fig. 6B), including descriptors of hydrophobicity and solvent exposure and of local structure and metal coordination alongside the original feature categories. For each ablation, we removed one feature and refit the model using the same cross-validation splits as for the full model. The paired change in mean validation AP quantified the contribution of each feature with the other features retained while controlling for differences in data splits. In the 103-sample model, removing any of seven features reduced mean validation AP (Fig. 6B). Individual removal of any of the remaining features left mean validation AP unchanged or increased it, suggesting a limited marginal contribution in the current model, possibly because of redundancy or noise.

**Figure 6.**
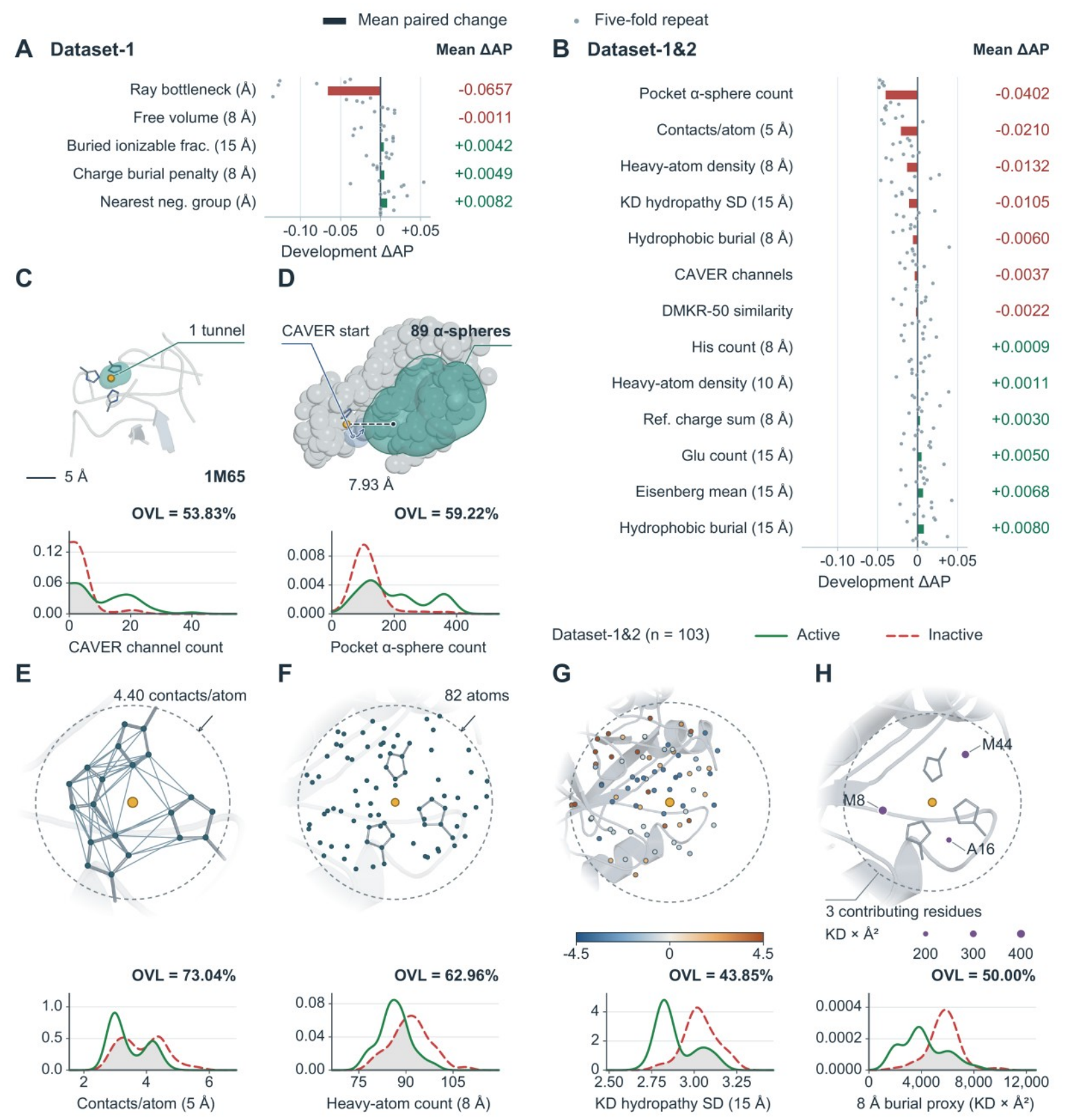
Individual feature ablation and structural descriptors of the zinc site. (A, B) Individual feature ablation for L2-regularized logistic regression on Dataset-1 and for the random forest on Dataset-1&2, respectively. Within the same cross-validation splits, paired differences (ΔAP) were calculated by subtracting the development-set AP of the full model from that of the model refitted without one feature. Blue-gray points indicate paired differences for each repeat of fivefold cross-validation. Horizontal bars and values to the right indicate means across repeats. (C–H) Six descriptors illustrated at the Zn300 site of chain A from experimental sample F4 (YcdX, PDB 1M65). Gold spheres indicate Zn. Normalized kernel density curves below each structural panel show the distributions in active and inactive samples from Dataset-1&2. The shaded gray area gives the overlap coefficient (OVL). (C) Number of tunnels identified by CAVER. Blue arrows indicate tunnel starting points and trajectories. (D) Number of α-spheres in the pocket identified by fpocket. The dashed line shows the distance from Zn to the center of the nearest α-sphere. (E) Protein heavy atoms and contacts between residues within a sphere of radius 5 Å centered on Zn. Contacts were defined by an interatomic distance of ≤4.5 Å. (F) Number of protein heavy atoms within a sphere of radius 8 Å centered on Zn. The distribution is expressed as atom counts, calculated by multiplying the number density used in (B) by the sphere volume. (G) The 77 residues within 15 Å of Zn are colored by their Kyte–Doolittle (KD) hydrophobicity values. (H) The 8 Å hydrophobic burial proxy weights buried residue surface areas by positive KD values. The area of each purple circle is proportional to the contribution of the corresponding residue.

Pocket and channel geometry showed the clearest predictive contribution across the two models. Pocket α-sphere count and CAVER channel count were among the seven features whose individual removal decreased mean validation AP. Removing them decreased mean AP by 0.0402 and 0.0037, respectively, with α-sphere count producing the largest single-feature decrease (Fig. 6B). fpocket uses a Voronoi tessellation to place α-spheres in voids between atoms and groups neighboring spheres to identify candidate pockets [41]. We counted the α-spheres in the selected pocket (Fig. 6D). CAVER used the coordinates of the target zinc ion as the starting point to search for paths to the protein surface with a minimum probe radius of 0.9 Å. We counted the resulting channel clusters [42] (Fig. 6C). The univariate distributions showed a higher density of active samples in the upper ranges of channel count and α-sphere count (Fig. 6C, D). More α-spheres may indicate a larger pocket that can accommodate the substrate and give it room to adopt a catalytically productive orientation. Multiple channels may allow the substrate to approach the catalytic zinc from different regions of the protein surface. Together, easier access to zinc and more space for productive binding could explain the associations of these features with activity.

Local structure and metal coordination yielded the next largest predictive contributions, primarily through contacts per atom within 5 Å of Zn and heavy-atom density within 8 Å of Zn. Removing these features individually lowered mean validation AP by 0.0210 and 0.0132, respectively, the second- and third-largest decreases (Fig. 6B). A contact was counted when two heavy atoms within the 5 Å sphere belonged to different residues and were separated by no more than 4.5 Å. Contacts per atom was calculated as twice the number of contact pairs divided by the total number of heavy atoms in the sphere (Fig. 6E). The heavy-atom density within 8 Å was the total number of heavy atoms divided by the sphere volume. Active proteins showed more pronounced peaks at low values for both measures (Fig. 6E, F). For example, the experimentally active 1M65 contained 82 heavy atoms within 8 Å of the zinc center (Fig. 6F), a count near the lower end of the training-set distribution. Looser packing within 5 and 8 Å of zinc may reduce steric hindrance as the reactive group of a substrate approaches the catalytic center, giving the substrate more room to orient in a catalytically productive conformation.

The standard deviation of Kyte–Doolittle (KD) hydrophobicity in the three-dimensional neighborhood of the zinc site was associated with experimentally measured activity. The original KD method uses a moving average along the protein sequence to characterize the overall hydrophobic or hydrophilic tendency of individual segments [43]. Here, we calculated the standard deviation of residue KD values within 15 Å of the Zn site to quantify hydrophobic heterogeneity within the spatial neighborhood. The 8 Å hydrophobic burial proxy sums the buried surface areas of residues with positive KD values, each weighted by its KD value. This descriptor captures the composition and extent of burial of hydrophobic residues near the zinc site.

In the Dataset-1&2 random forest, removing these features individually decreased development-set AP by 1.05 and 0.60 percentage points, respectively, ranking them fourth and fifth by mean AP decrease among the 13 features (Fig. 6B). Active samples generally had lower values for both descriptors (Fig. 6G, H). The highly active 1M65 in the independent test set followed this pattern. Its KD hydrophobicity standard deviation within 15 Å was 2.8, lower than that of 50 of the 52 inactive samples. Its 8 Å hydrophobic burial proxy was 1,017.75 KD × Å^2^, lower than that of all 103 development-set samples.

In 1M65, only Met8, Ala16, and Met44 contributed to the 8 Å hydrophobic burial proxy (Fig. 6H). Each had an estimated burial fraction exceeding 86%, suggesting that the low proxy value partly reflects the small number of contributing residues. If a lower value reflects fewer hydrophobic side chains projecting into the substrate pocket, it could leave more space for the phenyl ring of acetophenone and facilitate orientation of the carbonyl near zinc for reduction. Within the 15 Å neighborhood, the presence of hydrophilic arginine (KD = −4.5) alongside hydrophobic residues such as leucine and isoleucine may increase the spread of local KD values. An arginine side chain oriented toward the substrate could also form a hydrogen bond between its guanidinium group and the carbonyl oxygen, altering substrate orientation. These mechanistic interpretations remain to be tested using structures of enzyme–substrate complexes.

## 3 Discussion

We developed a reaction-specific workflow that combines local structural descriptors, small-sample machine learning, and experimental testing to predict whether natural proteins can catalyze a non-native reaction. MAHOMES and MAHOMES II classify metal-binding sites as catalytic or noncatalytic [19, 20]. Our models address activity for a specific reaction. CLIPZyme [44] and Horizyn-1 [22] learn from large collections of known enzyme–reaction pairs. Applying models of this kind to an underrepresented reaction can present a distribution shift. We used published activity measurements for acetophenone and related ketone reductions to train models, then assessed whether local structural descriptors predicted the target reaction. Expanding the training set improved the detection of active proteins on the same held-out set, supporting further iterations with new experimental measurements. In the next round, we will incorporate results for the 25 test samples into the training set and use active learning to prioritize candidates with high predicted activity, diverse scaffolds, or high prediction uncertainty. This round will test the model’s applicability to additional scaffolds. The workflow could also be applied to other enzyme-discovery tasks with limited activity data.

Six candidates derived from natural protein scaffolds exhibited the target ketone-reduction activity. Their annotated native functions span oxidoreduction, hydrolysis, lyase activity, and isomerization. Some candidates also differed in their enantioselectivity. The active set included YcdX, which has reported phosphatase activity [35]. The hits included a zinc hydrolase, glyoxalase II [36], and a zinc epimerase, L-ribulose-5-phosphate 4-epimerase [37]. To our knowledge, this study provides the first evidence of enantioselective acetophenone reduction by these two enzymes. Ji et al. demonstrated this type of reactivity in carbonic anhydrase [14]. Hoffnagle and Tezcan designed metalloproteins with predefined coordination geometries and observed differences in ketone-reduction activity across distinct metal-site environments [7]. Xu et al. used *de novo* design to produce efficient miniature metallo-ketoreductases around a predefined catalytic site [12]. Mining local zinc-site geometries across functional classes allowed us to identify additional natural scaffolds that support the same target reaction. These scaffolds provide starting points for optimizing activity and enantioselectivity and experimentally informed structural references for *de novo* enzyme design.

Pocket and tunnel descriptors made the largest combined contribution to model performance, followed by local structural and metal-coordination descriptors. This pattern is consistent with earlier work on active-site accessibility. In MAHOMES II, pocket accessibility, local protein density, and burial of ionizable residues in the second coordination shell helped distinguish catalytic and noncatalytic metal sites [20]. In our study, active proteins tended to have a lower standard deviation of residue hydrophobicity on the Kyte–Doolittle (KD) scale [43] within 15 Å of the zinc site. The feature-ablation analysis also indicated that this descriptor contributed to prediction. Feehan et al. used the standard deviation of hydrophobicity to describe pocket linings [19]. Here, the spatial variability of hydrophobicity near zinc was associated with activity for the target reaction. Side chains in the substrate-access tunnel or near the zinc center may affect substrate orientation by altering local hydration, electrostatics, or steric interactions. This association provides a testable hypothesis for protein design and a descriptor for prioritizing additional candidates.

The model’s ability to generalize remains limited by the composition of the training set. In a small dataset, an overrepresented family whose members largely share one activity label can lead the model to treat family-specific structural traits as signals of activity. Increasing dataset coverage will require sampling a wider range of scaffolds and enzyme families and including both active and inactive examples within each scaffold class. Binary labels also limit how precisely the model can describe catalytic performance. A common activity threshold facilitates candidate screening with small datasets, but samples with similar activities on opposite sides of the cutoff can receive different labels, amplifying the effect of measurement error. Increasing the number of labeled samples by roughly an order of magnitude under comparable assay conditions and including samples across a broad activity range could enable regression directly on measured reaction outcomes. This could improve activity estimates and support protein design.

## 4 Conclusion

We developed a small-sample learning approach based on the local structure of zinc sites to screen proteins for asymmetric acetophenone reduction. Using the Zn–His₃ coordination motif as a search criterion, we grouped 2,660 candidate sequences into 200 structural clusters and assayed 24 candidate proteins. Six candidates outside the carbonic anhydrase family exhibited activity, including enzymes for which this activity had not previously been reported.

Adding literature-derived activity measurements from Dataset-2 to Dataset-1 expanded the training set from 52 to 103 samples and increased scaffold diversity. After model selection was repeated, predictive accuracy and recall improved on the same 25 samples evaluated retrospectively. Feature ablation on Dataset-1&2 identified seven local structural descriptors that helped distinguish active from inactive proteins. The largest decreases in average precision (AP) followed removal of the pocket α-sphere count, contacts per atom within 5 Å of zinc, or heavy-atom density within 8 Å of zinc. We also identified an association between the standard deviation of KD hydrophobicity within 15 Å of zinc and activity.

In the next round, we will add the experimental activity measurements to the training set and select candidates based on predicted activity, scaffold diversity, and prediction uncertainty. The workflow connects structure-guided mining and experimental validation with iterative model updates, providing an approach for identifying enzymes that can catalyze non-native reactions across diverse natural scaffolds.

## 5 Methods

### 5.1 Dataset Construction and Feature Engineering

#### Construction of the Initial Training Dataset

The initial training dataset was based on the ketone reduction activity measurements reported in Supplementary Table S1 of Xu et al. (2026) [12]. The structural model of dMKR53 lacked reliable Zn coordinates for feature calculation. After structural quality control, dMKR1–52 were retained in Dataset-1, which contained 14 positive and 38 negative samples (Supplementary Table S1). Dataset-2 comprised 51 additional samples, including 17 CpCR samples, 13 human α-carbonic anhydrase samples, 12 TbSADH samples, three GcAPRD samples, and one sample each for KRED37, KRED39, RrADH-A, CpSADH (CPCR2), BsBDHA, and SsADH. The combined Dataset-1&2 contained 103 samples, of which 51 were positive and 52 were negative [14, 29, 30, 45–60].

#### Activity Labeling and Structural Verification

Ketone reduction yields or conversions were extracted from the original publications and their supplementary materials. Samples were labeled positive if the reported yield or conversion reached 10% under the conditions used in the source study. Activity records were organized and checked using Python and pandas [61]. Duplicate records for the same protein or variant were removed. To verify the correspondence between each sample and its reference structure, sequences from the literature were aligned to the reference structure chain sequences with Biopython’s PairwiseAligner [62]. For example, Cys37, His59, and Asp150 coordinate the catalytic Zn in the parent TbSADH structure [63]. The A85G/I86A/Q101A variant reduced a model diaryl ketone to the *(S)*-alcohol with 98% conversion and greater than 99% enantiomeric excess (ee), as reported in Table 2 of the source study [30]. Samples such as these broadened the range of zinc coordination geometries and enzyme scaffolds represented in the training dataset.

#### Sequence Grouping

Dataset-1&2 was partitioned into 38 sequence groups using thresholds of at least 80% for both sequence identity and bidirectional alignment coverage. The four largest groups, labeled 4C4O, dMKR-10, 1YKF, and 3D92, contained 18, 15, 13, and 11 samples, respectively. Cross-validation splits were made at the group level.

#### Structural Similarity Analysis

Pairwise TM-align comparisons were performed across the structures in Dataset-1&2 and those of the 25 experimentally tested proteins in TestSet-1 [31]. For each pair, the smaller of the two TM-scores normalized by the respective chain lengths was used to construct a similarity matrix in NumPy [64]. Distances were calculated as one minus this similarity score. Complete-linkage clustering at a similarity threshold of 0.70 was performed with the SciPy linkage and fcluster functions [65]. The 128 structures formed 31 clusters. The four largest clusters comprised medium-chain dehydrogenase/reductase (MDR) alcohol dehydrogenases and carbonyl reductases (38 structures), dMKR scaffold VII (37), α-carbonic anhydrases (14), and dMKR scaffold V (7). Together, these clusters accounted for 75.0% of the structures. The structural similarity network was constructed in NetworkX [66] and plotted with Matplotlib [67] (Fig. 4A).

#### Local Structure and Metal Coordination

Custom Python scripts were used to read the coordinates around the selected catalytic Zn center, following the metal-site characterization approaches of MAHOMES and MAHOMES II [19, 20]. Residue carbon centers, Zn–donor distances, coordination angles, and neighborhood statistics were computed with NumPy [64]. Nearby atoms and interresidue contacts were identified using SciPy’s cKDTree [65].

#### Hydrophobicity, Solvent Exposure, and the Second Coordination Shell

Residue hydrophobicity within 8 Å and 15 Å of Zn was summarized using the Kyte–Doolittle and Eisenberg scales [43, 68]. Solvent-accessible surface areas were calculated using the Shrake–Rupley method [69], with 128 sampling points per atom and a probe radius of 1.4 Å. The values were normalized to the maximum residue accessibilities reported by Tien et al. [70] and used to characterize buried residues and the solvent exposure of ionizable residues in the second coordination shell.

#### Pocket and Channel Characterization

Pocket volumes, polar and nonpolar surface areas, and α-sphere counts were obtained using fpocket [41]. The convex-hull area of the projected α-spheres was calculated with SciPy’s ConvexHull [65] to characterize the pocket cross-section through the Zn site. CAVER 3.0 [42] was run in Java with a probe radius of 0.9 Å and the catalytic Zn as the starting point to calculate channel counts, bottleneck radii, and throughput scores. The channel counts were recalculated from structures processed with the same cleaning procedure and retained among the final candidate features.

#### Substrate Docking and Reaction Geometry

During candidate descriptor development, substrate poses were predicted with the PyTorch-based [71] DiffDock v1.1 [72]. RDKit [73] was used to read the SDF files, verify ligand identity, and identify the reactive ketone carbonyl group. From the five highest-confidence poses, NumPy [64] was used to determine the shortest carbonyl O –Zn distance, the Zn–O–C angle of the corresponding pose, and the proportion of poses that met the geometric criteria.

#### Charge and Electrostatic Characterization

An empirical side-chain charge model was used to calculate the net charge near Zn and the distance from Zn to the nearest negatively charged site. Electrostatic potential and electric field proxies at the Zn site were estimated using reference side-chain charges at pH 7.

#### Candidate Feature Selection

A total of 142 descriptors were calculated. Six descriptors that were invariant across Dataset-1&2 were removed, leaving 136 for preliminary screening. Of these, 43 came from the existing workflow and 93 were implemented based on the literature, including eight in the initial group and 85 across nine subsequent groups. Before the final retraining, the CAVER bottleneck radius and 17 descriptors with missing values in the coverage check were excluded. The 118 remaining candidate features comprised 26 from the existing workflow and 92 based on the literature. They included 40 features for local structure and metal coordination, 32 for hydrophobicity and solvent exposure, 21 for acidic and basic residues and the second coordination shell, 15 for pockets and channels, and 10 for charge and electrostatics. Local structure and metal coordination accounted for 33.9% of the features.

### 5.2 Structure-Guided Mining

#### Protein Structure Analysis and Molecular Docking

Candidate protein structures that passed screening and sequence deduplication were clustered with Foldseek to obtain a set of representative structures [16]. TM-align was used to compare three-dimensional protein structures and calculate TM-scores [31]. Cavities and potential binding pockets were identified with fpocket, which provided pocket geometry and physicochemical descriptors [41]. CAVER was used to characterize potential channels between the candidate catalytic region and the protein surface, including their bottleneck radii, lengths, and throughput [42]. RDKit and Meeko were used to process substrate structures and prepare docking inputs [73, 74]. DiffDock predicted substrate binding poses and assigned confidence scores [72]. Additional docking centered on the selected Zn site was performed with AutoDock Vina 1.2.7 to compare substrate binding poses and docking scores [75, 76]. Protein structures, Zn coordination environments, candidate catalytic residues, binding pockets, and predicted substrate poses were visualized with PyMOL [77].

#### Data Processing, Statistical Analysis, and Machine Learning

Data integration, structural feature calculation, and statistical analysis were performed with custom Python scripts. Machine-learning models were compared in Python 3.10.17. NumPy was used for numerical and array operations, pandas for tabular data processing, and SciPy for scientific computing and statistical analysis [61, 64, 65]. Logistic regression, linear support vector machines, random forests, and gradient boosting models were implemented in scikit-learn, together with the associated preprocessing, model selection, and cross-validation procedures [78]. Figures were generated with Matplotlib [67]. Structural analysis and docking programs were run in separate computational environments to meet their respective dependency requirements.

#### Sources and Screening Strategy for the Candidate Protein Library

The candidate library was assembled from experimental Protein Data Bank (PDB) structures and AlphaFold-predicted structures corresponding to UniProt sequences [26, 28, 34]. Proteins were screened for a local site formed by three histidine (His) residues in three-dimensional space. The starting data were archived on June 9, 2026. The PDB branch included 7,812 experimental structure entries containing both a bacterial protein entity and a deposited zinc atom. The predicted-structure branch included 19,801 reviewed bacterial UniProt sequences, of which 19,760 were linked to archived AlphaFold models. The two sets were screened independently, and the resulting candidates were pooled for sequence deduplication and structural clustering (Fig. 2A).

#### Stepwise Screening of Experimental PDB Structures

The PDB branch began with 7,812 experimental structure entries. For each deposited Zn atom, the number of distinct His residues within 3.2 Å was counted. An entry passed the initial screen if at least one Zn atom had three or more distinct His residues within 3.2 Å. This step excluded 6,549 entries and retained 1,263. The archived 5 Å exclusion rule for competing metals was then applied to the candidate sites. This step removed another 21 entries, leaving 1,242 for stringent structural review.

Candidate sites were reviewed in the biological assembly of each entry. The bacterial origin of proteins carrying the candidate donor residues, the occupancy of the relevant atoms, and tag annotations were verified. Distances between His side-chain imidazole nitrogens and the candidate Zn centers were recalculated from the atomic coordinates. Zn–N contacts at distances of 1.8–2.6 Å qualified. Borderline contacts longer than 2.6 Å and no longer than 2.8 Å qualified only if a matching deposited metal-connectivity record existed and the recorded distance differed from the recalculated distance by no more than 0.08 Å. An entry passed review if one Zn center formed qualifying contacts with imidazole nitrogens from at least three distinct His residues. This step excluded 60 entries and retained 1,182. For each retained entry, the protein chains containing the three His residues used to identify the site were checked against a maximum length of 550 amino acids per chain. This length filter excluded 57 entries, yielding 1,125 PDB candidate entries.

### 5.3 Experimental Validation

#### Expression Plasmids and *Escherichia coli* Transformation

Recombinant proteins were expressed from pET22b plasmids carrying the gene of interest and an ampicillin-resistance marker. A 5 μL aliquot of plasmid solution was added to 50 μL of competent *Escherichia coli* cells. The mixture was incubated on ice for 30 min, heat-shocked at 42 °C for 60 s, and returned to ice for 2 min. After adding 500 μL of antibiotic-free LB broth, the cells were allowed to recover for 60 min at 37 °C with shaking at 200 rpm. The recovered cells were plated on LB agar containing 100 μg/mL ampicillin and incubated at 37 °C for 12–16 h.

#### Cell Culture and Induction of Protein Expression

A single colony was inoculated into 8 mL of LB broth containing 100 μg/mL ampicillin and grown for 12–16 h at 37 °C with shaking at 200 rpm. A 4 mL aliquot of the starter culture was transferred to 150 mL of LB broth containing the same concentration of ampicillin and grown at 37 °C with shaking at 200 rpm. When the OD₆₀₀ exceeded 0.6, IPTG and zinc sulfate heptahydrate stock solutions were added to final concentrations of 0.5 mM IPTG and 0.62 mM added zinc sulfate (expressed as Zn²⁺). Protein expression was induced at 20 °C with shaking at 200 rpm for 12–20 h.

#### Cell Harvest and Lysis

After induction, cells were harvested by centrifugation at 9,000 rpm for 10 min. The cell pellet was washed with buffer A (20 mM phosphate and 500 mM NaCl, pH 7.4) and centrifuged again at 9,000 rpm for 10 min. The supernatant was discarded, and the pellet was resuspended in 10 mL of buffer A. The suspension was cooled in an ice bath and passed through a high-pressure homogenizer at 1,250 bar for three to five cycles. The lysate was centrifuged at 17,500 rpm for 25 min, and the supernatant was collected and filtered for affinity chromatography.

#### Affinity Purification and Gel Electrophoresis

The target proteins were purified using a 5 mL HisTrap FF affinity chromatography column at a flow rate of 5 mL/min. Buffer B consisted of buffer A supplemented with 500 mM imidazole. The column was equilibrated with at least five column volumes of buffer A before loading the filtered supernatant. After loading, the column was washed with 4% buffer B in buffer A, corresponding to 20 mM imidazole. Bound proteins were eluted over 15 column volumes with a linear gradient from 4% to 100% buffer B, corresponding to 20–500 mM imidazole. Absorbance was monitored at 280 nm during elution, and fractions were collected. Protein purification was assessed by gel electrophoresis, and fractions containing the target protein were pooled.

#### Protein Dialysis

The pooled protein solution was transferred to dialysis tubing with a molecular weight cutoff of 14 kDa and dialyzed against Tris buffer (10 mM Tris and 150 mM NaCl, pH 7.4) at 4 °C for at least 12 h. The protein solution was recovered from the tubing, and the protein concentration was determined using the bicinchoninic acid (BCA) assay [79]. For the direct zinc-supplementation condition, purified enzyme was supplemented with 1.5 equiv of zinc before the activity assay. For the zinc-reconstituted condition, purified enzyme was supplemented with 10 equiv of zinc and then dialyzed for 12 h before the activity assay.

#### Enzymatic Reaction

Each reaction contained 400 μL of purified enzyme solution, 2.15 μmol of acetophenone, and 43 μmol of phenylsilane (20 equivalents relative to acetophenone). The two reagents contributed a combined volume of 5.7 μL, giving a total reaction volume of 405.7 μL and approximate final concentrations of 5.30 mM acetophenone and 106.0 mM phenylsilane. Reactions were incubated at 40 °C with shaking at 600 rpm for 12 h.

#### Reaction Extraction and Gas Chromatography

At the end of the reaction, 600 μL of ethyl acetate was added directly to the reaction mixture. The mixture was shaken for 2 min and centrifuged at 12,000 rpm for 10 min at 4 °C. A 1 μL aliquot of the upper organic phase was injected for gas chromatography. Reactants and products were identified by comparing their retention times with those of authentic standards and quantified using calibration curves.

### 5.4 Model Training and Evaluation

#### Training Datasets and the 118-Feature Input

We matched the experimental yields for acetophenone reduction reported in Table S1 of Xu et al. (2026) [12] to the corresponding designed structures. After checking the structures and their zinc sites, we retained dMKR1–dMKR52 as Dataset-1 (14 positive and 38 negative samples). We compiled another 51 records of proteins or variants from the literature to form Dataset-2 (37 positive and 14 negative samples). In both datasets, a sample was labeled positive if its yield or conversion was at least 10% under the assay conditions of the source study. The combined Dataset-1&2 comprised 51 positive and 52 negative samples. Of 142 original structural descriptors, we removed six invariant descriptors and the CAVER bottleneck radius. We then excluded 17 descriptors with missing values across the 128 samples in Dataset-1&2 and TestSet-1. Both training rounds therefore used the same 118 complete features, with no imputation.

#### Outer Development Folds and Inner Feature-Scoring Folds

For each training dataset, we performed 10 repetitions of fivefold cross-validation using predefined protein sequence groups. Samples from the same group stayed in the same fold, and the numbers of positive and negative samples were balanced across folds as closely as possible. In each repetition, each fold was held out in turn for development validation, and the other four folds were used for development training, yielding 50 outer training–validation splits per dataset. Each outer training split was further divided into three inner folds by protein group for scoring individual features. The outer validation split was used to evaluate the multifeature models. For example, the first outer split for Dataset-1 contained 42 training and 10 validation samples. The three inner training–validation splits contained 30 and 12, 29 and 13, and 25 and 17 samples, respectively.

#### Clipping and Scaling

For each feature, we estimated the mean *μ _j_* and population standard deviation *σ _j_* in the current training split. Training values and the corresponding validation values were clipped to within three population standard deviations of the training mean. Only features with a post-clipping range greater than 10*^−^*^12^ in the training split were eligible for selection. Four scalers were fitted to the clipped training data: z-score standardization, robust scaling, a quantile transform to a uniform distribution, and a quantile transform to a normal distribution. In the equations below, the mean *z̄_j_*, standard deviation *s _j_*, median *m_j_*, interquartile range *IQR _j_*, and empirical quantile mapping *F̂_j_* were estimated from the corresponding training split. Both quantile transforms used *min*( 100 *, n_train_* ) quantiles. The validation data were transformed using the corresponding clipping bounds and scaling parameters.

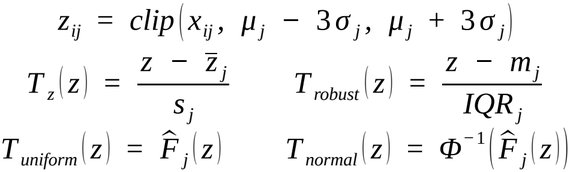

#### Scoring and Selecting Features within Folds

Within each inner fold and for each scaling method, we fitted a separate L2-regularized logistic regression model with *C* = 0.05 for each feature. Average precision (AP) was calculated from the continuous predicted probabilities of the positive class in the validation split. Samples with identical prediction scores were grouped at the same threshold. The quantities *P _j_* and *R _j_* denote precision and recall at that threshold, respectively. Unusable features were assigned a constant prediction, for which AP equals the positive fraction of the validation fold. Features were ranked by mean AP across the three inner folds in descending order, with ties broken by feature ID. Absolute Pearson correlation coefficients were then calculated on the clipped, unscaled values in the outer training split. Features were considered in rank order and retained if their absolute correlations with all previously selected features did not exceed *τ* , until *k* features had been selected.

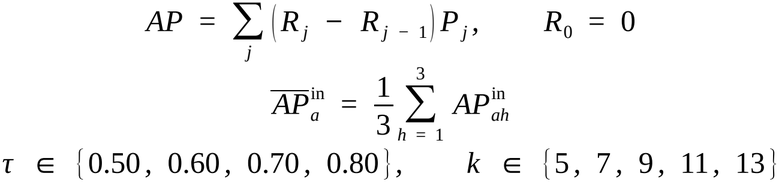

#### L2-Regularized Logistic Regression

The *k* features selected for the fold formed the input vector *x_i_*, where *y_i_ ∈* {0,1 } denotes the activity label and *n* is the number of training samples. The model mapped a linear score to the probability of the positive class. Coefficients were fitted by minimizing the mean binary log loss with an L2 penalty. For the multifeature model, we evaluated *C* values of 0.005, 0.02, 0.05, 0.2, and 1.0 and used the L-BFGS solver with an initial limit of 5,000 iterations.

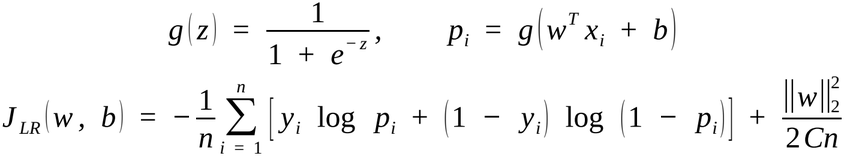

#### Linear Support Vector Machine

The decision score was *f_i_* = *w^T^ x_i_* + *b*, with *s_i_* = 2 *y_i_ −* 1 denoting the signed class label and *n_yi_* denoting the number of training samples in the same class as sample *i*. The model weighted each class inversely to its frequency and was fitted with squared hinge loss and L2 regularization using LIBLINEAR [80]. The values tested for *C* were 0.015, 0.05, 0.15, 0.5, and 1.0.

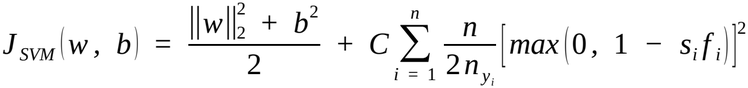

#### Random Forest

We fitted 200 classification trees to bootstrap samples of the outer training split. At each split, ⌊√*k* ⌋ candidate features were considered, and the split was selected by the weighted decrease in Gini impurity [81]. Let *π_c_* be the fraction of samples of class *c* at a given node, and let *p_t_* ( *x* ) be the positive fraction in the terminal node reached by a sample in tree *t*. The forest averaged these probabilities across trees. The maximum number of leaves per tree and the minimum number of samples per leaf were each set to either 3 or 5.

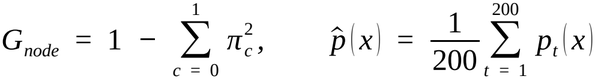

#### Gradient-Boosted Trees

The initial model score was the log odds of the positive fraction *π* in the outer training split. Each boosting round sampled 80% of the training data and fitted a regression tree with at most three leaves to the negative gradient of the binary log loss [82]. For the set *R* of samples assigned to a given leaf in that round, the leaf output was calculated with one Newton update. The resulting tree *h_m_* was then added to the model with a fixed learning rate *η* = 0.05. The number of boosting rounds *M* was set to either 25 or 50, and the minimum number of samples per leaf was set to either 3 or 5.

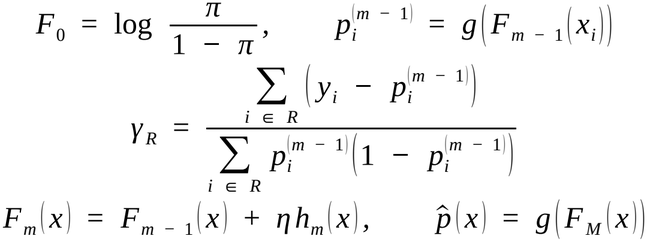

#### Configuration Evaluation and Model Selection

We combined four scaling methods, four Pearson correlation thresholds, five feature counts, and 18 hyperparameter settings across four algorithms to obtain 1,440 candidate configurations per training dataset. Each configuration was fitted using the features selected for the corresponding outer split. AP was calculated for the fitted model on both the training and held-out validation splits. The linear support vector machine used decision scores for AP, whereas the other models used predicted probabilities for the positive class. All 50 splits were evaluated for 1,440 configurations on Dataset-1 and for 1,368 configurations on Dataset-1&2. The remaining 72 configurations on Dataset-1&2 could not select all 13 features in some splits at a Pearson correlation threshold of 0.50. For the valid configurations, *Ā* denotes mean development AP across the 50 splits, *GAP* denotes the mean signed difference between training and development AP, and *SD* denotes the sample standard deviation of the ten repetition means. Configurations were ranked by *J^∗^* .

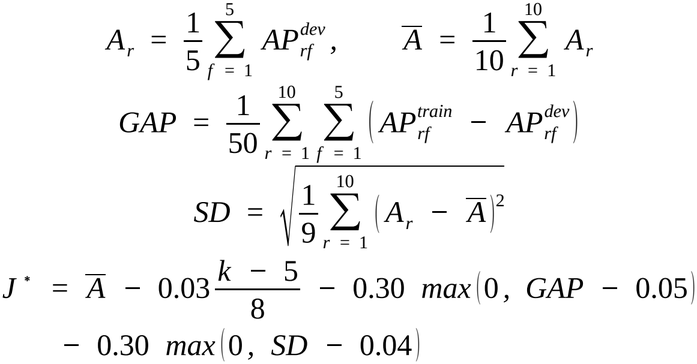

#### Final Feature Selection and Refitting

For each configuration, we aggregated the features selected across the 50 outer splits. For feature *a* in split *b*, *I _ab_* was set to 1 if selected and 0 otherwise. Each selection contributed one base vote, weighted by both the single-feature AP and the multifeature model AP. Both adjustments accounted for the positive fraction *p* in the corresponding validation split. The single-feature adjustment was averaged across the three inner folds and then clipped to [0,1]. Features were ranked by total vote, with ties broken in order by selection frequency, mean single-feature AP, and feature ID. The correlation filter was reapplied to clipped values from the full training dataset at the Pearson threshold for each configuration to identify *k* final features. For each algorithm, we selected the highest-ranked configuration by *J^∗^* that could retain *k* features, then compared these four configurations. The five-feature logistic regression was refitted to all 52 samples in Dataset-1, and the 13-feature random forest was refitted to all 103 samples in Dataset-1&2. The preprocessing parameters, selected features, fitted classifier, and classification threshold were saved for each model.

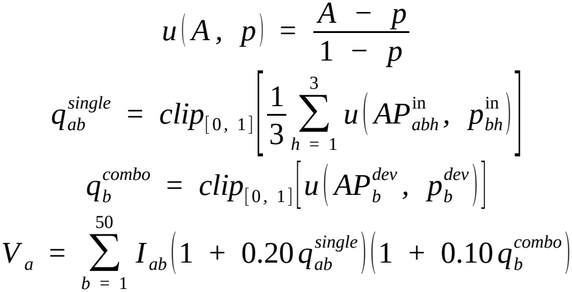

#### Retrospective Evaluation on TestSet-1

The two frozen models were evaluated separately on the 25 previously assayed TestSet-1 samples, including eight positive and 17 negative samples. The test data were processed using each model’s clipping bounds, scaler, and fixed feature set. Continuous predicted probabilities for the positive class were used to calculate AP. Samples were classified as positive when the probability was strictly greater than 0.50, and the predicted classes were used to compute the Matthews correlation coefficient (MCC), *F*_1_, and the confusion matrix. The AP, MCC, and *F*_1_ for the Dataset-1 model were 0.3454, −0.1400, and 0, respectively. The corresponding values for the Dataset-1&2 model were 0.6687, 0.4901, and 0.6667. Confusion matrices show observed classes in rows and predicted classes in columns, ordered positive then negative on both axes.

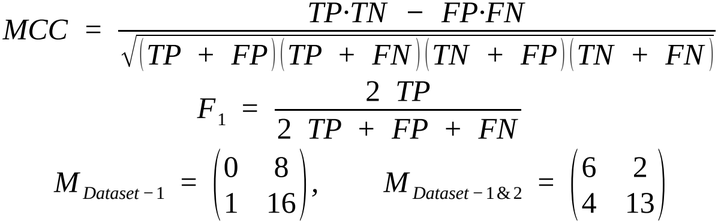

## Notes

### Competing Interest Statement

The authors have declared no competing interest.

### Funding

- National Natural Science Foundation of China: 226B1019

